# Structure and function of the human organic anion transporter OATP2B1

**DOI:** 10.64898/2026.12.23.776201

**Authors:** Jiali Wang, Aaron P. Owji, Alec Kittredge, Yu Zhang, Tingting Yang

**Author notes:** Correspondence: Tingting Yang, Yu Zhang. These authors contributed equally to this work (Jiali Wang, Aaron P. Owji, Alec Kittredge).

## Abstract

Organic anion transporting polypeptide 2B1 (OATP2B1) plays a critical role in the uptake of endogenous metabolites and therapeutic drugs, yet its structure-function relationships remain poorly understood. Here, we establish whole-cell patch clamp recording as a functional assay for OATP2B1 and show that it is associated with robust Cl⁻ currents. We determine the cryo-EM structure of human OATP2B1 in an inward-open conformation at 3.4 Å resolution. Structure-guided mutagenesis and electrophysiology identify critical residues in the gating apparatus and substrate-binding cavity, as well as an extracellular disulfide-bond network required for optimal transporter function. Together, our findings provide a structural and functional framework for understanding OATP2B1.

## Introduction

Membrane transporters connect the extracellular environment with intracellular physiology by controlling the movement of metabolites, signaling molecules, and therapeutic agents across cellular membranes. Organic anion transporting polypeptide (OATP) family members play an important role in this process by transporting various anions^1^. Among them, OATP2B1 is widely expressed in the intestine, liver, kidney, brain, heart, lung, placenta, and other tissues, mediating the cellular uptake of a wide range of endogenous substrates, such as estrone-3-sulfate, dehydroepiandrosterone sulfate, pregnenolone sulfate, prostaglandin E2, taurocholic acid, and zincphyrin, as well as pharmaceutical compounds including statins, antibiotics, and anticancer and antidiabetic medications^2,3^. Numerous clinical trials have been launched to investigate its role in influencing drug pharmacokinetics, and several HIV protease inhibitors such as ritonavir and atazanavir were found to inhibit OATP2B1-mediated transport at clinically relevant concentrations, suggesting its role in drug–drug interactions^3–7^. Importantly, OATP2B1 expression is upregulated in numerous cancers including breast, thyroid, glioma, prostate, and testicular cancers, which may serve as a double-edged sword by facilitating the uptake of hormones and nutrients to promote tumor growth, while enhancing the uptake of certain chemotherapeutic drugs to improve their anticancer efficacy^8–15^. In addition, its expression is also altered in chronic liver disease, inflammatory bowel disease, and pulmonary inflammation, suggesting that OATP2B1 activity is dynamically remodeled under pathological conditions^16–20^. Despite the broad physiological and pharmacological relevance, the molecular mechanisms that govern OATP2B1’s transporter function are still poorly understood.

OATP transporters are proposed to operate via a mechanism that involves conformational switches between inward-facing (open to the cytoplasm) and outward-facing (open to the extracellular space) conformations, allowing substrate binding and translocation across the membrane. Recent structures of OATP1B1, OATP1B3, and OATP2A1 have begun to define the architecture of OATP substrate-recognition sites and the electrostatic interactions that stabilize inward- and outward-facing conformations^21–25^. However, OATP family members differ substantially in primary sequence, and OATP2B1 shares less than 60% sequence identity with these structurally characterized paralogs. Therefore, the molecular determinants of OATP2B1 gating and substrate recognition remain elusive.

Another equally important limitation is the lack of a real-time measurement for OATP2B1 function. Conventional uptake assays using radiolabeled or fluorescent substrates and analytical methods such as liquid chromatography–mass spectrometry (LC-MS) measure net intracellular substrate accumulation rather than transporter activity alone, such that the observed signal also reflects passive diffusion, efflux, and intracellular binding^1–3^. This caveat may contribute to the inconsistency in OATP2B1-mediated drug uptake^2,3^. Furthermore, these methods have limited time resolution and are less suited for studying the regulation of OATP2B1 by other cellular factors.

Here, we combine electrophysiological recording, cryogenic electron microscopy (cryo-EM), and structure-guided mutagenesis to investigate the function and structure of human OATP2B1. We establish whole-cell patch clamp recording as a functional assay for OATP2B1 and find that it is associated with Cl⁻ currents. We determine the cryo-EM structure of OATP2B1 in an inward-open conformation at 3.4 Å resolution, which illustrates the substrate-binding domains, electrostatic interactions involved in gating, and the extracellular disulfide-bond network.

Together, our findings characterize fundamental structure-function relationships of OATP2B1.

## Results

### Patch clamp recordings of OATP2B1

Previously, the transporter activity of OATP2B1 has been studied by the uptake of radiolabeled or fluorescently labeled substrates^2,3,26^, but a direct measurement of the cross-membrane anion transport is still lacking. To address this deficit, we performed whole-cell patch clamp using HEK293 cells transiently expressing OATP2B1. Tiny currents were recorded in N-methyl D-glucamine (NMDG)-Methanesulfonate (MES) or Na-MES solutions (Fig. 1), suggesting that OATP2B1 barely mediates NMDG^+^, MES⁻ or Na^+^. In sharp contrast, robust currents were recorded in NMDG-Cl solutions (Fig. 1), suggesting that OATP2B1 is associated with Cl⁻ currents. These results established whole-cell patch clamp recording of Cl⁻ currents as a direct functional assay for OATP2B1 in transiently transfected HEK293 cells.

**Figure 1.**
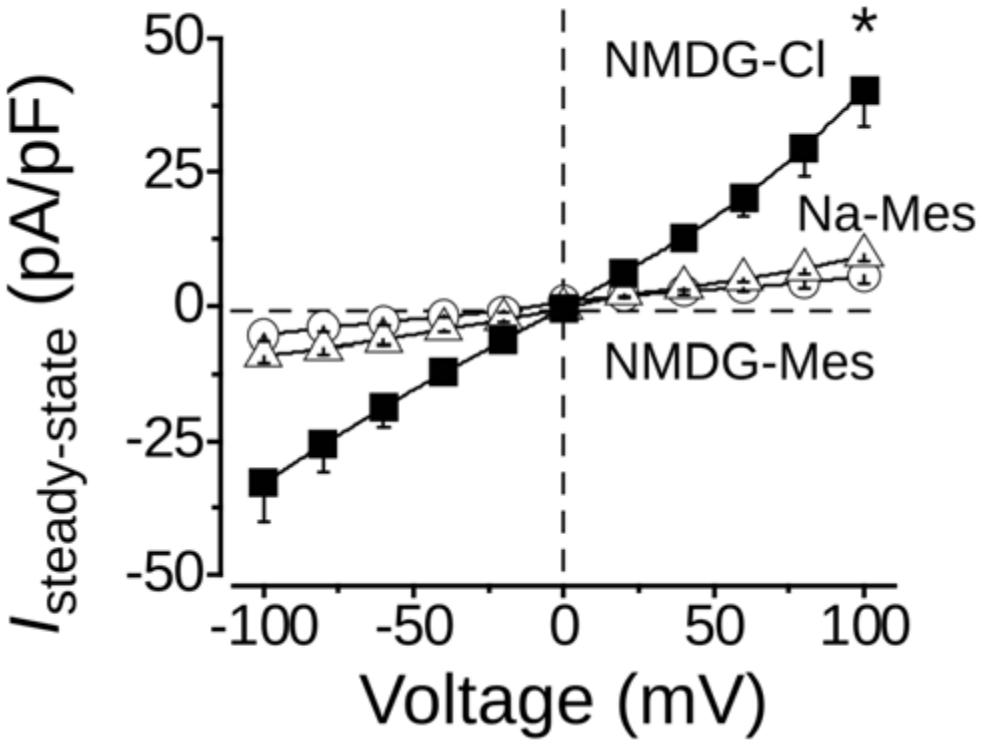
**Patch clamp recording of OATP2B1-associated Cl**⁻ **transport in HEK293 cells.** Population current density-voltage (I-V) relationships in HEK293 cells transiently expressing OATP2B1, with 150 mM NMDG-MES (open circle), Na-MES (open triangle), or NMDG-Cl (solid square) in both internal and external solutions; *n* = 5-6 for each point; \**p* < 0.05 compared to NMDG-MES. All error bars are presented as mean values ± SEM.

### Cryo-EM structure of OATP2B1

To elucidate the architecture of OATP2B1, we purified human OATP2B1 and solved its cryo-EM structure at 3.4 Å resolution (Fig. 2a-c, Supplementary Fig. 1 and Supplementary Table 1). OATP2B1 adopts a canonical 12-transmembrane (TM) architecture organized into two pseudosymmetrical domains: an N-terminal domain (NTD) and a C-terminal domain (CTD), each comprising six TM helices (Fig. 2b and Supplementary Fig. 1g). Both the N- and C-termini are located intracellularly. A prominent extracellular domain (ECD), including a Kazal-like fold stabilized by disulfide bonds, extends from the loop between TM9 and TM10 (Fig. 2b and Supplementary Fig. 1g). Overall, OATP2B1 shares a conserved fold with other structurally defined OATP family members, such as OATP1B1, OATP1B3 and OATP2A1^21–25^.

**Figure 2.**
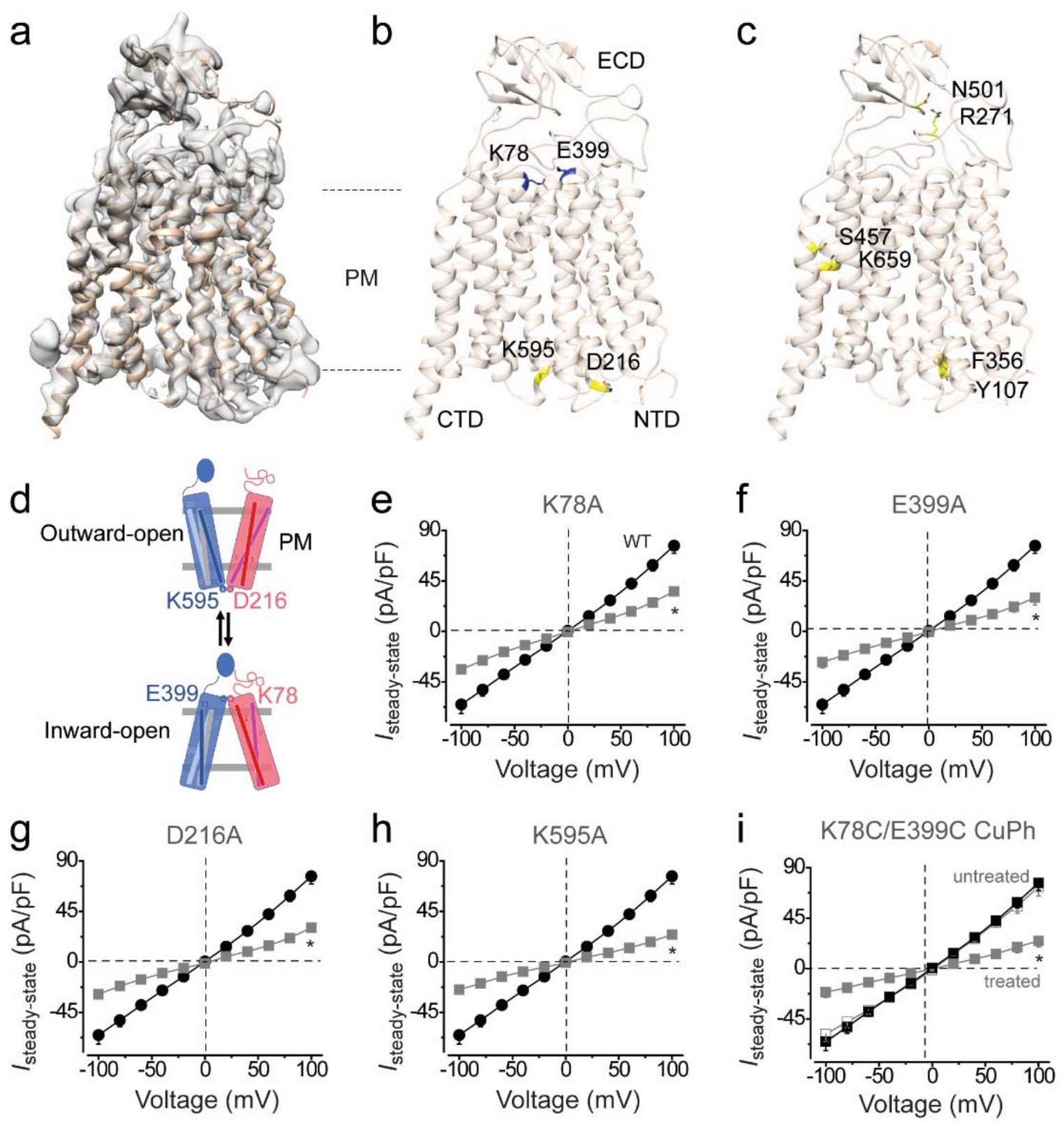
The gating apparatus of OATP2B1. (**a**) Density map of OATP2B1 in the apo inward-open state. (**b, c**) Ribbon model of OATP2B1 in the apo inward-open state with critical residues indicated. PM, plasma membrane; ECD, extracellular domain; EG, extracellular gate; CTD, C-terminal domain; NTD, N-terminal domain. (**d**) A diagram of OATP2B1 in the outward- and inward-open states. (**e-h**) I-V relationships in HEK293 cells expressing the indicated OATP2B1 mutant (gray), namely K78A (**e**), E399A (**f**), D216A (**g**) and K595A (**h**), compared to the WT OATP2B1 (black); *n* = 5-6 for each point; \**p* < 0.05 compared to WT. (**i**) I-V relationships in HEK293 cells expressing the OATP2B1 double mutants K78C/E399C when untreated (open gray) or treated with CuPh (solid gray), and WT OATP2B1 (solid black) was shown as a reference. *n* = 5-6 for each point; \**p* < 0.05 compared to WT, by two-tailed unpaired Student’s *t* test. All error bars are presented as mean values ± SEM.

### Conserved gating architecture

The structure captures OATP2B1 in an inward-open conformation, in which the extracellular gate is closed (Fig. 2d). A conserved electrostatic interaction between K78 and E399 forms the extracellular gate (Fig. 2b, d), analogous to R57-E364 in OATP1B1 (Supplementary Fig. 2)^21,22^. Structure-based alignment predicts that the intracellular gate is formed by D216 and K595 (Fig. 2b, d), corresponding to the conserved D198-K568 pair in OATP1B1 (Supplementary Fig. 2)^21,22^.

To examine the functional contributions of the predicted key residues on OATP2B1, we individually substituted each of them with alanine, generating four single alanine substitution mutants (K78A, E399A, D216A, and K595A, respectively). They were analyzed by whole-cell patch clamp in transiently transfected HEK293 cells. Each of these mutations significantly decreased Cl⁻ currents (Fig. 2e-h), suggesting that these residues are critical for OATP2B1 gating and function. We also generated double-cysteine mutants K78C/E399C to enable oxidative cross-linking of the predicted gate-forming residue pairs by copper phenanthroline (CuPh), which is expected to restrict conformational transitions and thus impair the transporter function. OATP2B1-K78C/E399C transiently expressed in HEK293 cells conducted robust Cl⁻ currents (Fig. 2i, open), which was significantly inhibited by CuPh treatment (Fig. 2i, dark grey). These results reaffirm that K78 and E399 form the extracellular gate.

### State-dependent intrinsic interaction networks

In the inward-facing cryo-EM structure, the extracellular leaflet is stabilized by a local polar/electrostatic interaction network (Supplementary Fig. 3a, b). Specifically, E399 engages S74 through a short polar contact, and S71 forms a hydrogen-bonding interaction with N410. In the same region, D623 establishes a compact polar cluster with S83 and S84, consistent with a stabilizing hydrogen-bond network at the extracellular leaflet (Supplementary Fig. 3a, b). In addition, K396 forms a tight salt bridge with E77, further supporting a leaflet-proximal electrostatic latch in the inward-open conformation, while a more distal S84–Y642 contact is also observed, consistent with a weaker/conditional polar interaction (Supplementary Fig. 3a, b). By contrast, K78 and E399 are positioned in proximity but do not satisfy a strict salt-bridge distance criterion in the refined inward-open structure, suggesting that their coupling may be electrostatic and/or become tighter in other conformational states.

In terms of the outward-open conformation, the homology model from OATP1B1 (PDB: 8HNB) predicts formation of a prominent intracellular electrostatic interaction between D216 and K595, while K595 is further embedded within an acidic environment, reinforcing charge complementarity at the intracellular leaflet (Supplementary Fig. 3c, d). In addition, K433 is positioned in proximity to N222, forming a potential polar interaction, while R588 engages the backbone carbonyl of N220 and may further interact with S221, collectively consolidating the intracellular interface (Supplementary Fig. 3c, d). Nearby residues, including H436 and S221, as well as T596 and S212, appear to participate in auxiliary hydrogen-bonding interactions that further stabilize the outward-open state (Supplementary Fig. 3c, d).

Most of the single alanine substitution mutants for each of the residues within the predicted gating network exhibited reduced Cl⁻ currents (Supplementary Fig. 4), supporting a state-dependent gating mechanism in which alternating electrostatic interactions stabilize inward- and outward-facing conformations.

### Substrate-binding cavity and electrostatic coordination

The interface between the NTD and CTD forms a central cavity that likely accommodates amphipathic organic anion substrates. A direct comparison with the substrate-bound OATP1B1 structure reveals several highly conserved charged residues along the transport pathway that likely play key roles in substrate binding, including K70, E95 and R607, corresponding to K49, E74 and R580 on OATP1B1, respectively (Fig. 3a and Supplementary Fig. 2 and 5a, b)^21,22^.

**Figure 3.**
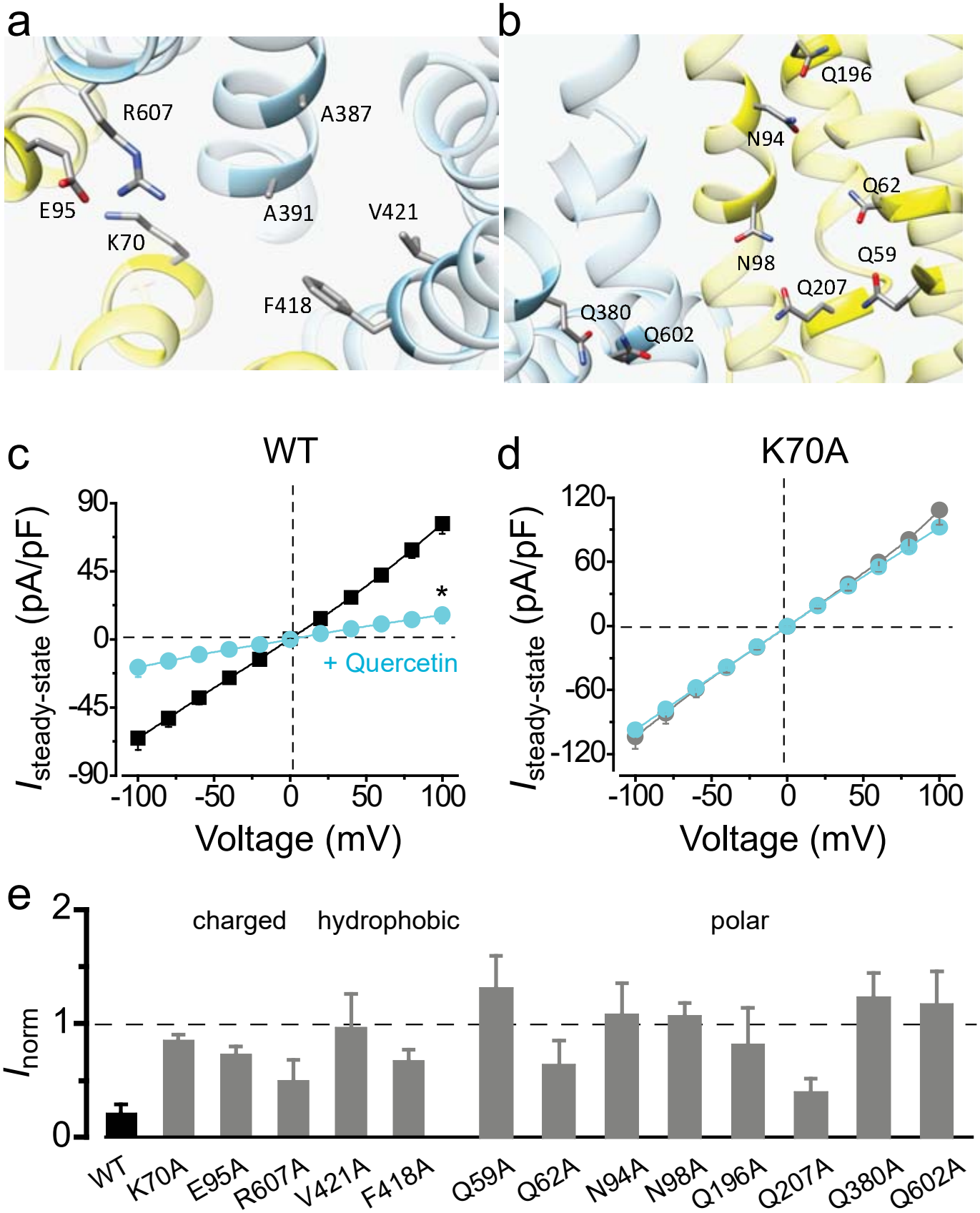
Critical residues on OATP2B1 for substrate binding. (**a, b**) Critical charged and hydrophobic residues (**a**) and the cluster of uncharged polar residues (**b**) along the transport pathway of OATP2B1. (**c, d**) I-V relationship in HEK293 cells expressing OATP2B1 WT (**c**) or K70A (**d**) in the absence (black or gray) and presence (light blue) of 200 µM quercetin; *n* = 5-6 for each point. \**p* < 0.05 compared to no quercetin, by two-tailed unpaired Student’s *t* test. (**e**) Bar chart showing the steady-state current densities at +100 mV from cells transiently expressing the indicated OATP2B1 construct in the presence of 200 µM quercetin normalized to no quercetin; *n* = 5-6. All error bars are presented as mean values ± SEM.

Moreover, the hydrophobic residues A387, A391, V421 and F418 create a hydrophobic binding pocket (Fig. 3a), analogous to that on OATP1B1 formed by F356, Y352, and F386, which is crucial for interaction with the hydrophobic part of amphipathic substrates^21,22^.

Interestingly, there is a cluster of polar uncharged residues facing the transport pathway in OATP2B1, including Q59, Q62, N94, N98, Q196, Q207, Q380 and Q602 (Fig. 3b and Supplementary Fig. 5c, d). They may contribute to the ability of OATP2B1 to translocate substrates across the membrane, as polar uncharged residues have been previously shown to play an important role in substrate binding for another transporter SLC10A2^27,28^. Notably, only 2 of these 8 clustered polar residues (N98 and Q196) are conserved in OATP1B1 (N77 and N178, respectively, Supplementary Fig. 2), potentially underlying the functional divergence between these paralogs.

Quercetin has been well-established as an inhibitor rather than a transported substrate of OATP2B1^29,30^. The inhibitory effect of quercetin is believed to be attributed to its structural compatibility with the OATP2B1 substrate-binding cavity. As a polyphenolic compound with a planar aromatic scaffold, multiple hydrogen-bond donors/acceptors, and weakly acidic properties at physiological pH, quercetin fits the general physicochemical profile of known OATP substrates. Consistent with this, application of 200 μM quercetin significantly reduced OATP2B1-mediated Cl⁻ currents in HEK293 cells (Fig. 3c), indicating functional coupling between substrate interaction and transporter-mediated current.

Although no exogenous substrate was included during cryo-EM sample preparation, an unassigned density was observed near the intracellular side of the transmembrane bundle (Supplementary Fig. 6a). This density is adjacent to a pocket enriched in aromatic and basic residues, including F231, F583, F603, H579, I211, R607, and Q207 (Supplementary Fig. 6b, c). These residues collectively form a mixed hydrophobic–electrostatic environment that could stabilize amphipathic substrates during intracellular release. Notably, W611 is positioned adjacent to the critical residue R607, forming an aromatic scaffold along with F603, F583, F231 and F242 within the central cavity that may facilitate hydrophobic interactions with amphipathic substrates (Supplementary Fig. 6d).

We individually substituted the predicted substrate-interacting residues with alanine and analyzed the resulting mutants by whole-cell patch clamp. Notably, the R607A mutant has been previously reported to exhibit reduced transporter activity^31^, and thus was used as a positive control here. As expected, Cl⁻ currents of most substrate-binding-site mutants were not significantly affected by quercetin (Fig. 3d, e and Supplementary Fig. 7). These results confirm the critical roles of these predicted residues in substrate binding, and suggest that quercetin inhibits OATP2B1 by engaging the substrate-binding cavity and interfering with the conformational transitions required for transport.

### Extracellular disulfide bonds in OATP2B1

The cryo-EM structure reveals an extensive network of intramolecular disulfide bridges within the extracellular loops of OATP2B1, including C465–C557, C489–C541, C495–C516, C504–C553, C520–C539, C626–C639, and C177–C633 (Fig. 4a, b). The spatial arrangement of these disulfide linkages suggests that they rigidify extracellular loops surrounding the substrate entry pathway. By restricting loop flexibility, this disulfide network may help maintain the geometry of the extracellular gate and maintain the electrostatic landscape required for anionic substrate recognition. Such extensive disulfide stabilization is consistent with the extracellular oxidative environment and resembles structural features observed in other multi-pass transporters.

**Figure 4.**
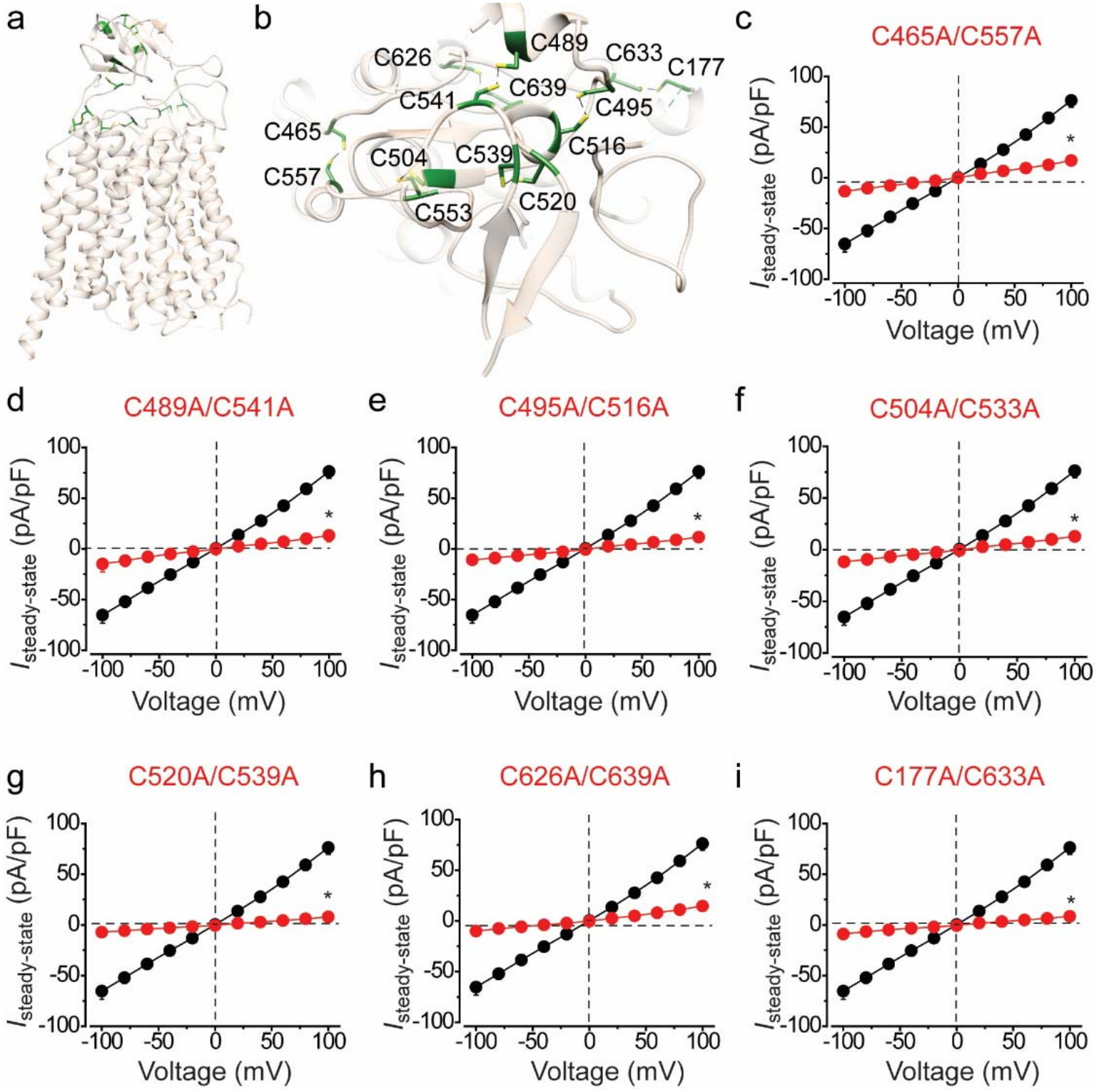
The network of extracellular disulfide bonds in OATP2B1. (**a**) Side view of the OATP2B1 model with extracellular cysteines forming disulfide bridges highlighted in green. (**b**) Close-up top view (rotated) of the disulfide bonds forming cysteines. (**c-i**) I-V relationships in HEK293 cells expressing the indicated OATP2B1 double mutant (red), namely C465A/C557A (**c**), C489A/C541A (**d**), C495A/C516A (**e**), C504A/C533A (**f**), C520A/C539A (**g**), C626A/C639A (**h**) or C177A/C633A (**i**), compared to the WT OATP2B1 (black); *n* = 5-6 for each point. \**p* < 0.05 compared to WT, by two-tailed unpaired Student’s *t* test. All error bars are presented as mean values ± SEM.

Patch clamp analysis of the paired cysteine-to-alanine mutants demonstrated that disruption of each of the seven disulfide bonds led to a significant reduction in transport-associated currents (Fig. 4c-i), indicating that each disulfide linkage contributes to optimal transporter function. Collectively, the structural and electrophysiological data support an important role for the extracellular disulfide-bond network in maintaining the conformational integrity and functional activity of OATP2B1.

## Discussion

In this study, we established patch clamp recordings as a functional electrophysiological readout of OATP2B1 and solved the cryo-EM structure of human OATP2B1 at 3.4 Å resolution. Patch clamp recordings reveal that OATP2B1 is associated with robust Cl⁻ currents, while the cryo-EM structure and structure-guided mutagenesis identify key residues involved in gating, substrate recognition and the extracellular disulfide-bond network. Collectively, these findings provide information on the fundamental properties of the OATP2B1 transporter.

Comparison of our OATP2B1 structure with previously solved OATP paralog structures reveals a conserved overall architecture characteristic of the OATP/SLCO family, including the canonical 12-transmembrane helical bundle and the inward-facing central cavity^21–25^. The core fold aligns closely with that of other OATPs, supporting a shared alternating-access mechanism. However, notable differences are observed in the extracellular loops and select transmembrane helices that contribute to the substrate-binding pocket. In particular, subtle shifts in helix orientation and side-chain composition reshape the central cavity, potentially accounting for the distinct substrate specificity and pH sensitivity reported for OATP2B1 relative to hepatic paralogs such as OATP1B1 and OATP1B3^4,32,33^. In addition to variations within the binding cavity, differences in cytoplasmic loop organization and surface-exposed regulatory regions may underlie isoform-specific regulatory properties. Together, the comparison highlights a conserved transport scaffold adapted through localized structural modifications to support the unique functional and pharmacological profile of OATP2B1, providing a framework for interpreting isoform-selective substrate recognition and regulation.

While this work was being prepared for publication, cryo-EM structures of human OATP2B1 in the apo and ligand-bound states were reported by Chen et al.^34^. Their structures are consistent with the overall architecture observed in our study and provide independent structural support for several residues identified in our functional analyses, including A387, A391, V421, R607, H579, Q380, F242 and W611. Our findings complement these structures by providing electrophysiological characterization and functional insights into the gating apparatus and extracellular disulfide-bond network of OATP2B1.

## Methods

### Cell lines

HEK293 cells were purchased from ATCC (CRL-1573), and cultured in DMEM (4.5 g/L glucose, Corning 10013CV) supplemented with 10% fetal bovine serum. HEK293F cells were purchased from Thermo Fisher Scientific (R79007) and cultured in FreeStyle™ 293 Expression Medium supplemented with 2% fetal bovine serum. No mycoplasma contamination was found by DAPI staining.

### Transfection

20-24 h before transfection, cells were split into new 3.5 cm culture dishes at 50% confluency. Plasmids were transfected using the PolyJet Transfection Reagent (SignaGen SL100688). The transfection mix was removed after 4-8 h, and cells were washed with PBS and fed with fresh media until downstream analysis or harvest.

### Electrophysiology

Whole-cell patch clamp recording was conducted 24-96 h after splitting or transfection of cells with EPC10 patch clamp amplifier (HEKA Electronics) controlled by Patchmaster v2x90.5 (HEKA)^35,36^. Micropipettes were pulled and fashioned from filamented 1.5 mm thin-walled glass (WPI Instruments). Series resistance was typically 1.5-2.5 MΩ, with no electronic series resistance compensation. Experiments were conducted at room temperature (23 ± 2 °C). Liquid junction potentials were measured and corrected using HEKA built-in functions. The standard pipette (internal) solution contained (mM): 146 CsCl, 2 MgCl_2_, 5 EGTA, 2 MgATP (added fresh), 10 HEPES, pH 7.3 adjusted with NMDG. CaCl_2_ was added to achieve a free Ca^2+^ concentration of 1 μM as calculated by the MaxChelator Program and verified using a Ca^2+^ ion-selective electrode. The standard extracellular solution contained (mM): 140 NaCl, 5 KCl, 2 CaCl_2_, 1 MgCl_2_, 15 glucose, 10 HEPES, pH 7.4 with NMDG. Solution osmolarity was adjusted to 290∼310 mOsm/L with glucose, and ∼5 mOsm lower in the internal solutions than the external solutions of the same experiment. Solution changes were performed manually. Quercetin was added to the external solution.

### Electrophysiological data collection and analyses

Traces were acquired at a repetition interval of 4 s. Currents were sampled at 25 kHz and filtered at 5 or 10 kHz. I-V curves were generated from a group of step potentials (−100 to +100 mV from a holding potential of 0 mV). Data were processed off-line in Patchmaster. Statistical analyses were performed using built-in functions in OriginPro 8.5. The “*n*” value in patch clamp recording figure legends indicates the total number of individual cells.

### Molecular cloning

All constructs were made by site-directed mutagenesis PCR with the In-fusion Cloning Kit (Takara, 638948) and verified by sequencing.

### Protein purification

HEK293F cells overexpressing human OATP2B1-GFP-His via the BacMam system (Thermo Fisher Scientific) were harvested on day 3 of expression. Cells were pelleted and sonicated on ice in resuspension buffer containing protease inhibitors. Insoluble fraction was removed by low speed centrifugation at 10,000 × g for 10 min and cell membranes were collected by ultracentrifugation at 100,000 × g for 1 hour at 4 °C. Cell membrane pellet was re-suspended in resuspension buffer and subjected to detergent extraction by 2% w/v DDM for 2 h at 4 °C with gentle rocking. The detergent extracted membrane fraction was cleared of insoluble material by ultracentrifugation at 100,000 × g for 20 min and the cleared lysate was incubated with Ni-NTA resin for 1 h with gentle rotation. Ni-NTA was washed with 75 mM imidazole containing buffer, eluted with 250 mM imidazole containing buffer, buffer exchanged on a 50 kDa concentrator, and GFP was removed by TEV protease treatment followed by Ni-NTA reverse purification. The purified OATP2B1 was subjected to size-exclusion chromatography on a Superose 6 increase 10/300 in gel filtration buffer containing 0.05% w/v DDM, 200 mM NaCl, 30 mM HEPES, pH 7.8, and no glycerol. There was one major peak at 16.72 mL, which was concentrated to 230 uL at a final concentration of 2.3 mg/mL for nanodisc assembly. Protein was incubated with MSP 1D1 and soluble polar soy lipids at a ratio of 1:4.5:45 (OATP2B1:MSP:lipid) for 1 h on ice, followed by gentle rotation with biobeads overnight. On the next day, biobeads were removed by 0.2 micron centrifugal filter device, and the filtered protein was loaded onto a Superdex 200 Increase 10/300 column and subjected to size-exclusion chromatography in detergent-free gel filtration buffer (pH 7.4). The peak containing OATP2B1 and MSP1D1 eluted at 12.26 mL and was concentrated to 5 mg/mL.

### Grid preparation

All grids were prepared on a FEI Vitrobot Mark IV. All cryo-EM grids were made with UltrAuFoil R0.6/1 300 mesh (Quantifoil) and were plasma treated in batches of up to 4 immediately before use. The Vitrobot was equilibrated to 100% humidity and 10 °C for at least 1 h. prior to use.

### Data collection

Final grids were imaged on a Titan Krios G3i (Thermo Fisher Scientific) equipped with a K3 direct electron detector (Gatan) and a BioQuantum energy filter. Data were collected with Leginon 3.5 at a nominal magnification of 105,000 ×, corresponding to a calibrated physical pixel size of 0.83 Å per pixel. Movies were recorded in non-CDS mode as 50-frame stacks over 2.5 s, with a dose rate of 16 e⁻/pixel/s, resulting in a total accumulated dose of 58 e⁻/Å^2^ (1.16 e⁻/Å^2^ per frame). An energy filter slit width of 20 eV was applied during data collection.

### Image processing

The data for OATP2B1 in the apo inward-open state were collected on two separate Krios sessions, which were processed separately until final particle stacks were combined for 3D refinement. Movies underwent motion correction by MotionCor2 through the RELION 3.0 GUI with a 7 × 5 patch, which allowed Bayesian polishing at a later stage. Motion-corrected micrographs were imported to cryoSPARC v4.7.1 for subsequent processing. 6,185 micrographs underwent CTF estimation by Patch CTF and micrographs with CTF fit worse than 4.5 Å were discarded, leaving 4,831 micrographs. Blob picks were 2D classified to generate 2D templates for template picking. 5,143,897 template picks underwent multiple rounds of 2D classification and a final stack of 121,239 particles were kept for non-uniform refinement. 64,224 particles underwent Bayesian polishing in RELION, ab initio reconstruction, homogeneous refinement and local refinement with a global mask including all protein while excluding the nanodisc belt. A mask encompassing the nanodisc belt but excluding protein was used for signal subtraction. Signal subtracted particles underwent 2D classification and only those exhibiting clear alpha helices were kept for subsequent homogeneous reconstruction using alignments from the previous refinement (3.75 Å), followed by local refinement with a global mask (3.53 Å), and a final round of local refinement with a tighter mask on the protein region and excluding nanodisc region, which refined to 3.41 Å. Local resolution based local filtering was used to generate the map used for model building and refinement.

### Model refinement

The AlphaFold model corresponding to OATP2B1 was downloaded from the AlphaFold database (AF-O94956-F1-model_v4). The model was rigid body fit into the local filtered cryo-EM map and iteratively refined into the map density with Coot and Phenix real space refinement. Regions not clearly supported by cryo-EM density were trimmed, which correlated well with residues having AlphaFold PLDDT values of ∼60 or lower, except for residues 145-157, which have low PLDDT but do have corresponding low resolution density to support their placement. Seven cysteine disulfide bonds were modeled based on Cys-Cys distances in the refined model and the initial AlphaFold model.

### Statistics and Reproducibility

A sufficient number of samples were examined to reach statistical conclusion according to the specific method utilized in that experiment. Statistically significant differences (*p* < 0.05) between means of two groups were determined by two-tailed unpaired Student’s t test. Data are presented as mean values ± SEM.

### Data Availability

The atomic models and cryo-EM reconstructions of the OATP2B1 structure will be deposited to the Protein Data Bank and Electron Microscopy Data Bank. The access codes will be included in the manuscript upon publication. All materials are available from the corresponding author upon request.

## Acknowledgments

We thank the Unrestricted Grant from Research to Prevent Blindness (RPB) to the Department of Ophthalmology at Columbia University. Cryo-EM data were collected in the National Center for Cryo-EM Access and Training (NCCAT) and the Simons Electron Microscopy Center located at the New York Structural Biology Center, supported by the NIH Common Fund Transformative High Resolution Cryo-Electron Microscopy program (U24 GM129539) and by grants from the Simons Foundation (SF349247) and NY State Assembly.

## Author Contributions

J.W. designed research, maintained HEK293 culture, performed patch clamp recordings, analyzed data and helped with figures; A.P.O. designed research, performed protein purification and cryo-EM experiments, analyzed data, and helped with figures; A.K. designed research, generated constructs, purified proteins, made figures and helped write the paper; Y.Z. and T.Y. designed research, analyzed data, made figures and wrote the paper.

## Additional Information

Correspondence and requests for materials should be addressed to Tingting Yang and Yu Zhang.

---

**Supplementary Figure 1.**
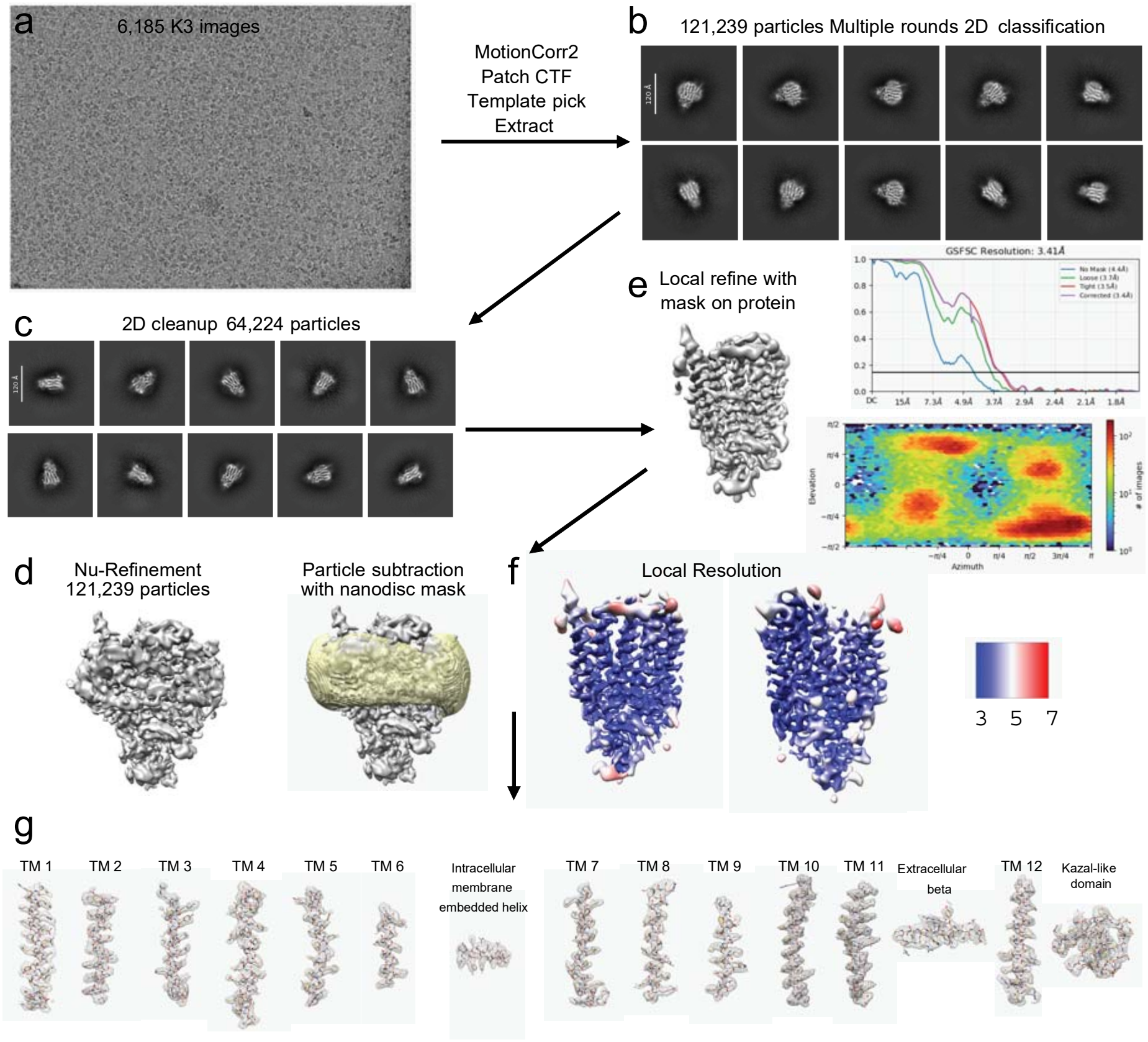
Processing pathway for the OATP2B1 cryo-EM dataset. (**a**) Representative micrograph. (**b, c**) Representative 2D classes. (**d**) Non-uniform refinement and particle subtraction using a mask encompassing the nanodisc belt. (**e**) *Left*, the side view of density map; *right*, FSC curves *(top*) and the orientation distribution plot (*bottom*). (**f**) Local resolution maps. *Inset*, color key. (**g**) Representative cryo-EM densities for indicated regions are shown with the corresponding atomic models.

**Supplementary Figure 2.**
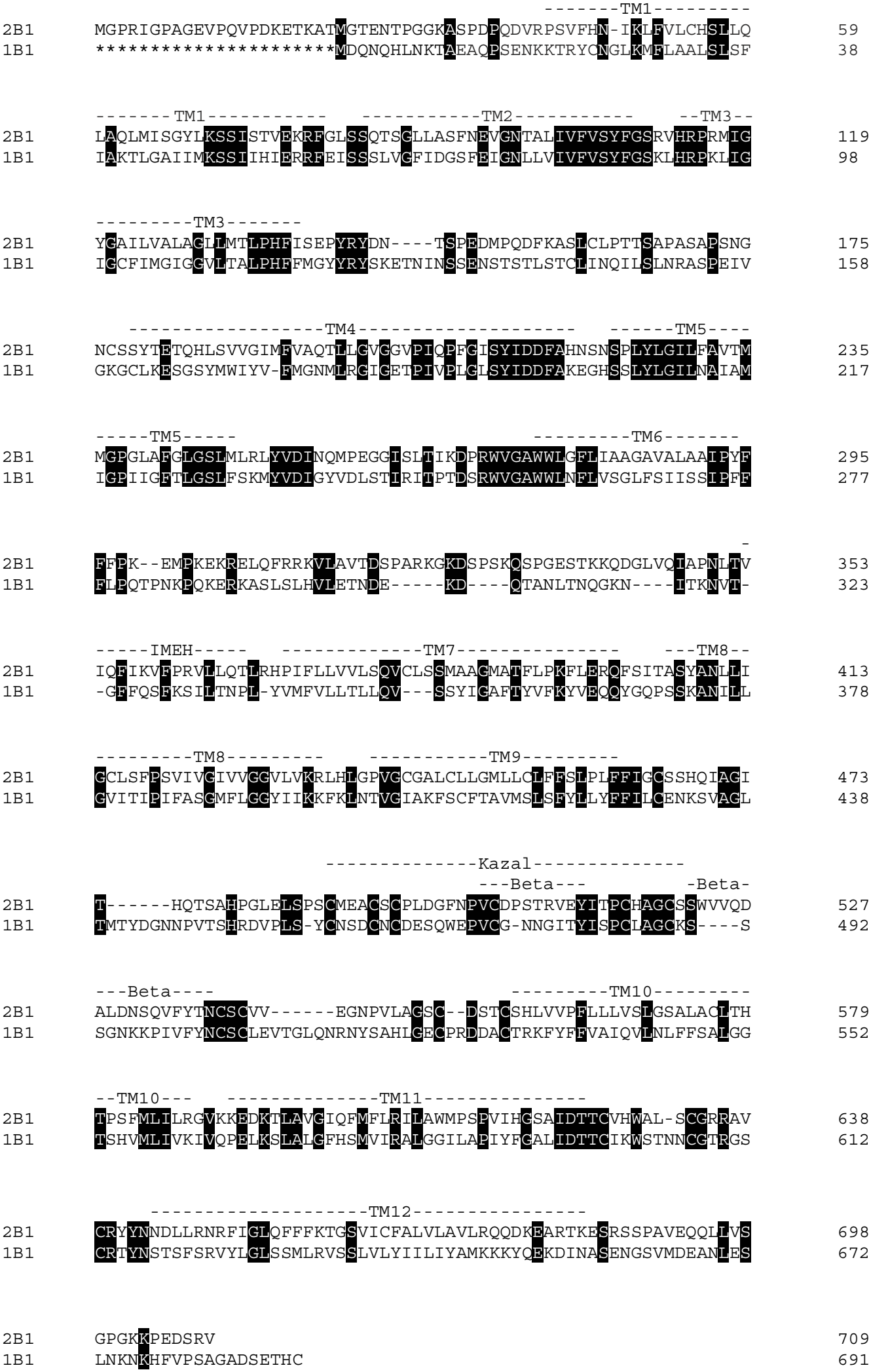
Sequence alignment of human OATP2B1 and OATP1B1. Identical residues from the two sequences are highlighted with a black background. TM, Transmembrane helix; IMEH, intracellular membrane-embedded helix; Kazal, Kazal-like domain (core); Beta, Beta sheet.

**Supplementary Figure 3.**
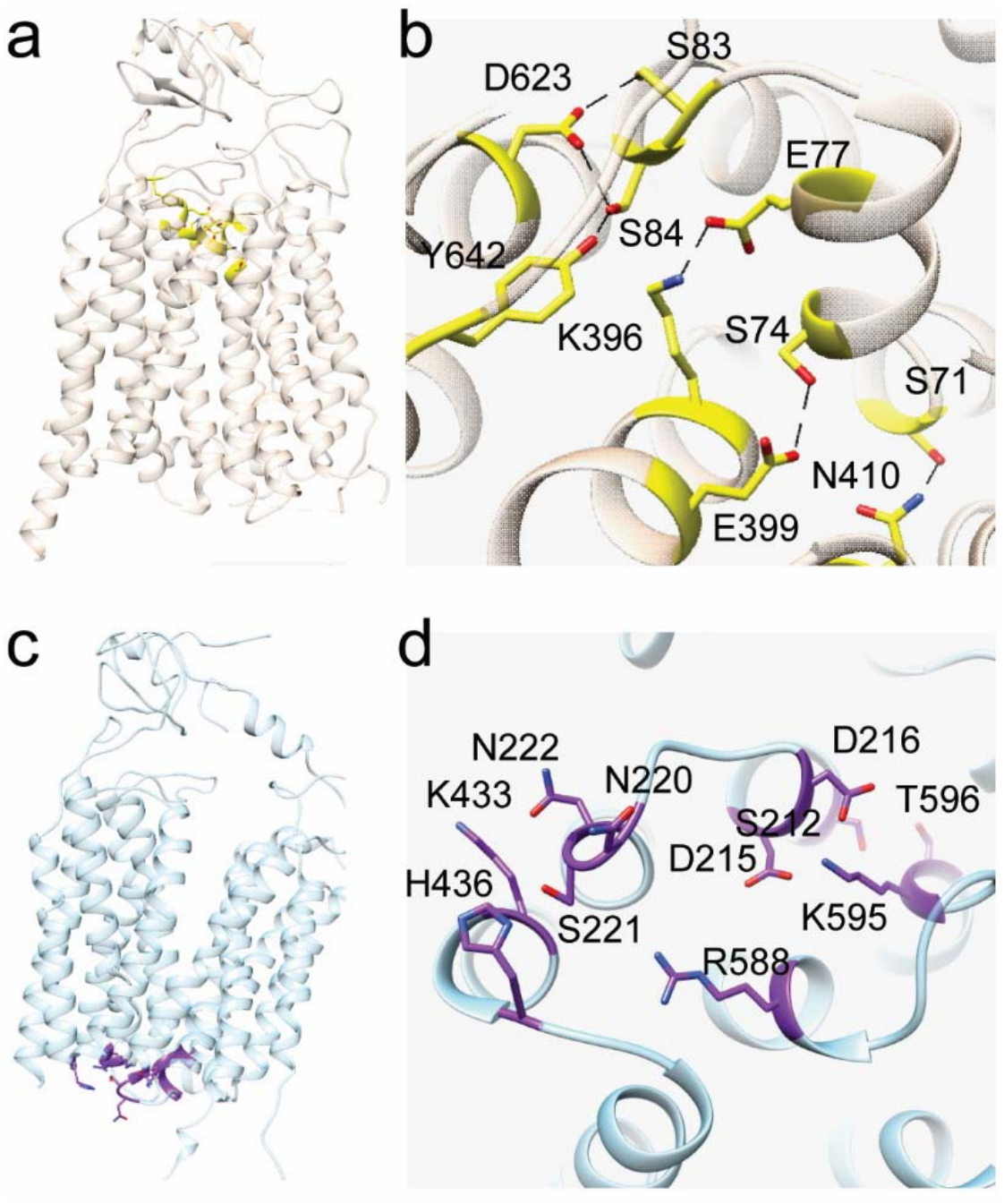
Structural illustration of critical residues involved in OATP2B1 gating. (**a**) Side view of inward-open OATP2B1 cryo-EM model highlighting critical residues near the extracellular gate. (**b**) Close-up of the extracellular gate region with local polar/electrostatic interactions depicted as dotted lines and interacting residue side chains labeled. (**c**) Side view of predicted outward-open OATP2B1 homology model highlighting critical residues near the intracellular gate. (**d**) Close-up of the intracellular gate region with predicted interacting residue side chains labeled.

**Supplementary Figure 4.**
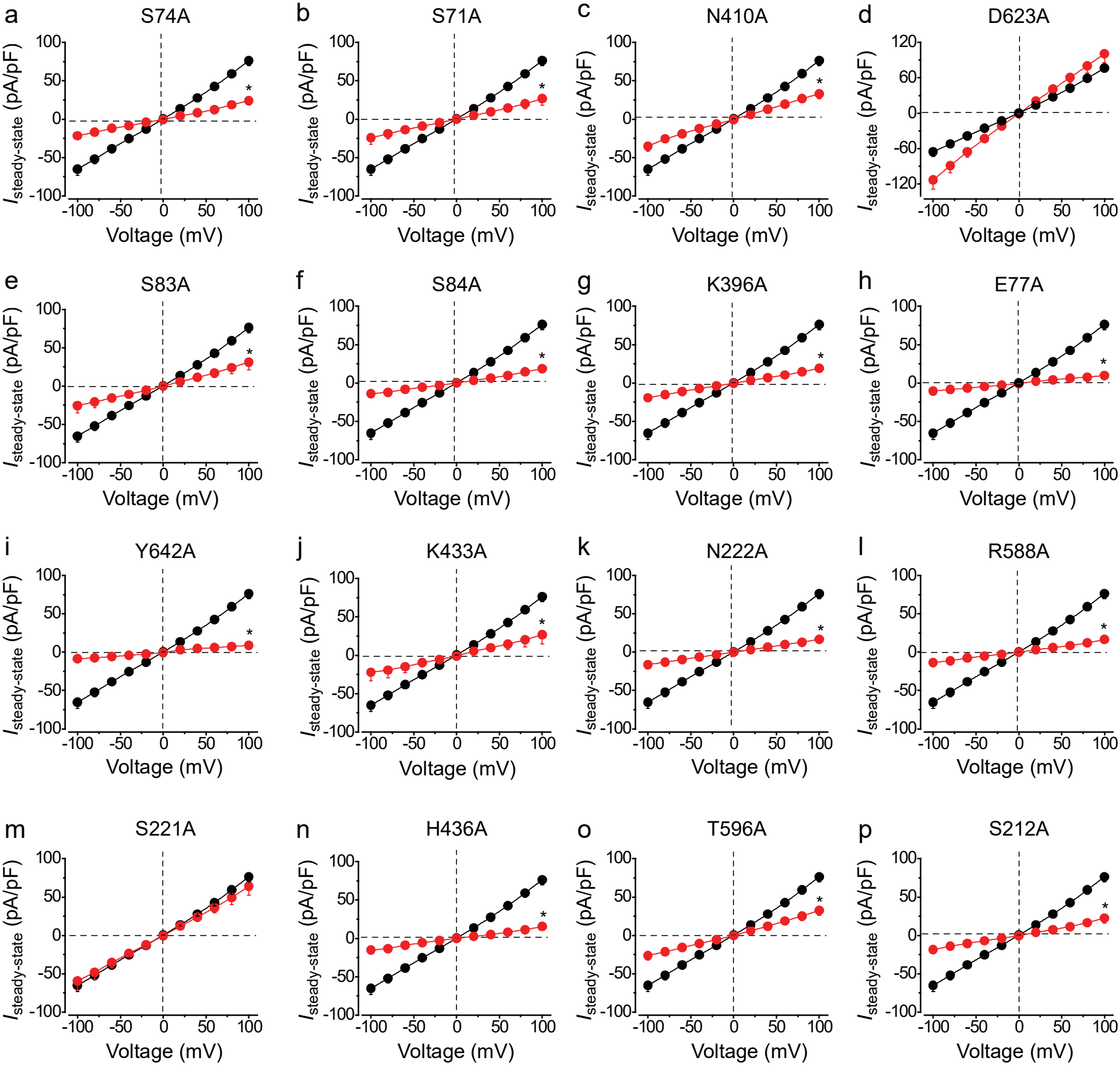
Functional analysis of critical residues involved in gating. (**a-p**) I-V relationships from HEK293 cells expressing the indicated mutant (red) OATP2B1, namely S74A (**a**), S71A (**b**), N410A (**c**), D623A (**d**), S83A (**e**), S84A (**f**), K396A (**g**), E77A (**h**), Y642A (**i**), K433A (**j**), N222A (**k**), R588A (**l**), S221A (**m**), H436A (**n**), T596A (**o**) or S212A (**p**), compared to the WT OATP2B1 (black); *n* = 5-6 for each point. \**p* < 0.05 compared to WT, by two-tailed unpaired Student’s *t* test. All error bars are presented as mean values ± SEM.

**Supplementary Figure 5.**
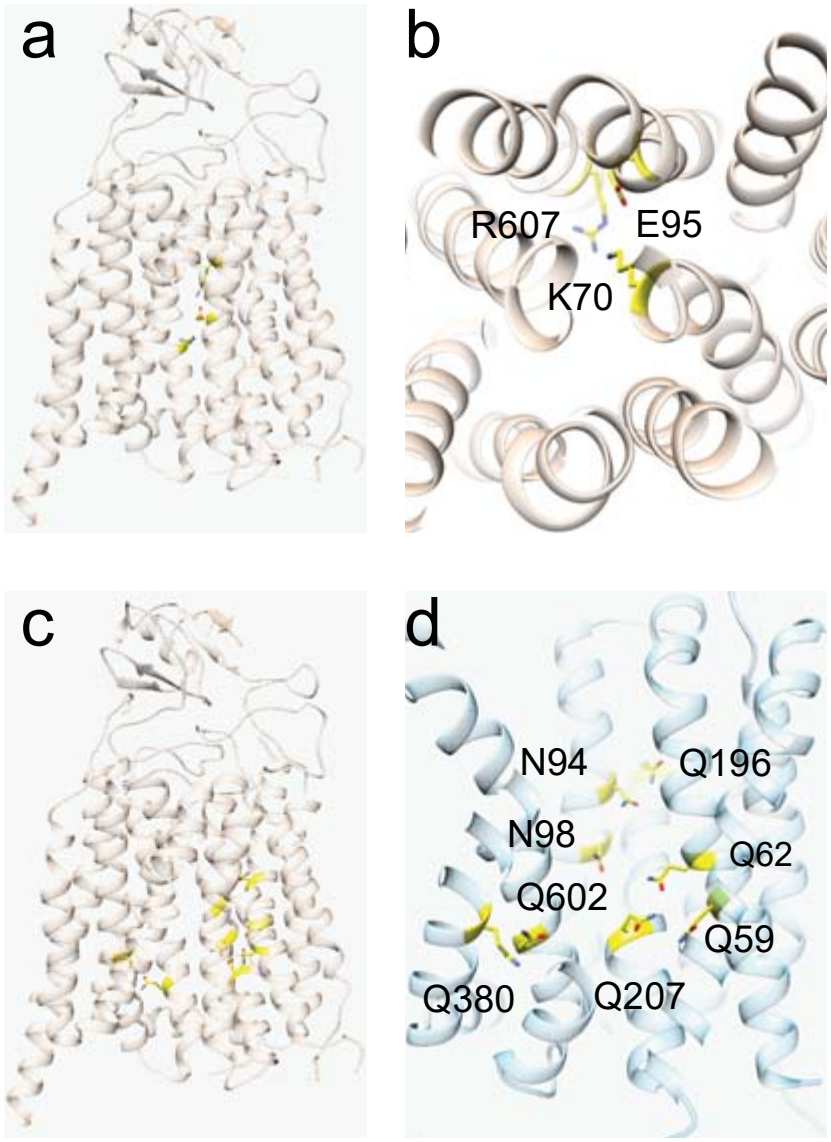
Structural illustration of critical residues involved in substrate binding. (**a**) Side view of OATP2B1 inward-open cryo-EM model highlighting highly conserved charged residues (compared to the substrate-bound OATP1B1 structure) along the transport pathway for substrate binding. (**b**) Close-up top view of the highlighted residues in **a**. (**c**) Side view of OATP2B1 cryo-EM model highlighting a cluster of polar uncharged residues predicted to contribute to substrate binding. (**d**) Zoom-in side view of the highlighted residues from **c** in OATP2B1 outward-open homology model.

**Supplementary Figure 6.**
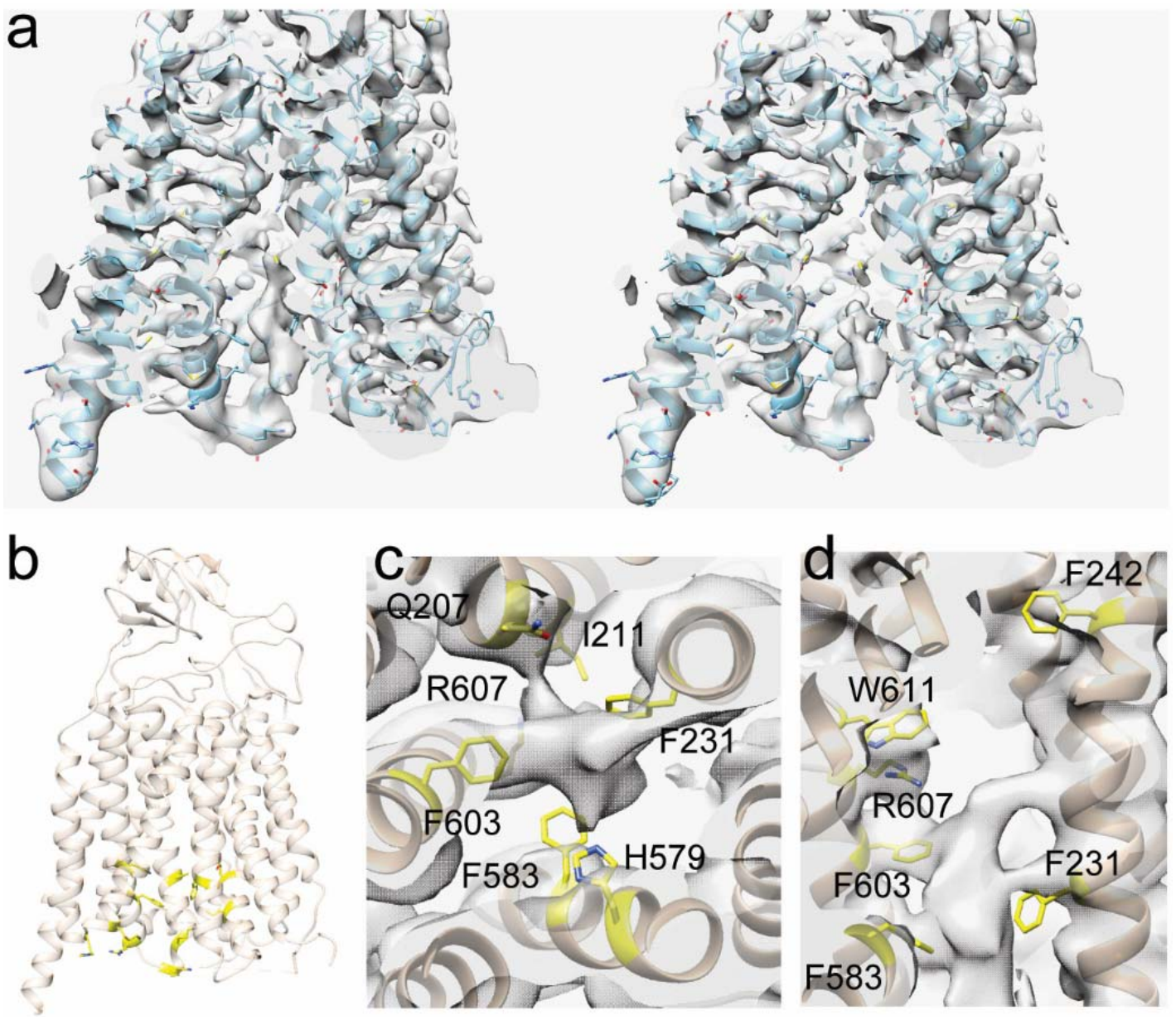
Structural illustration of intracellular residues potentially involved in substrate binding. (**a**) Cryo-EM density of OATP2B1 showing an unassigned density near the intracellular side of the transmembrane bundle. *Left*, sigma = 8; *right*, sigma = 10. (**b**) Side view of OATP2B1 inward-open cryo-EM model highlighting aromatic and basic residues that collectively form a hydrophobic–electrostatic pocket adjacent to the unassigned density. (**c**) Close-up top view of the highlighted residues in **b**. (**d**) Close-up side view of residues that form an aromatic scaffold near the unassigned density within the central cavity.

**Supplementary Figure 7.**
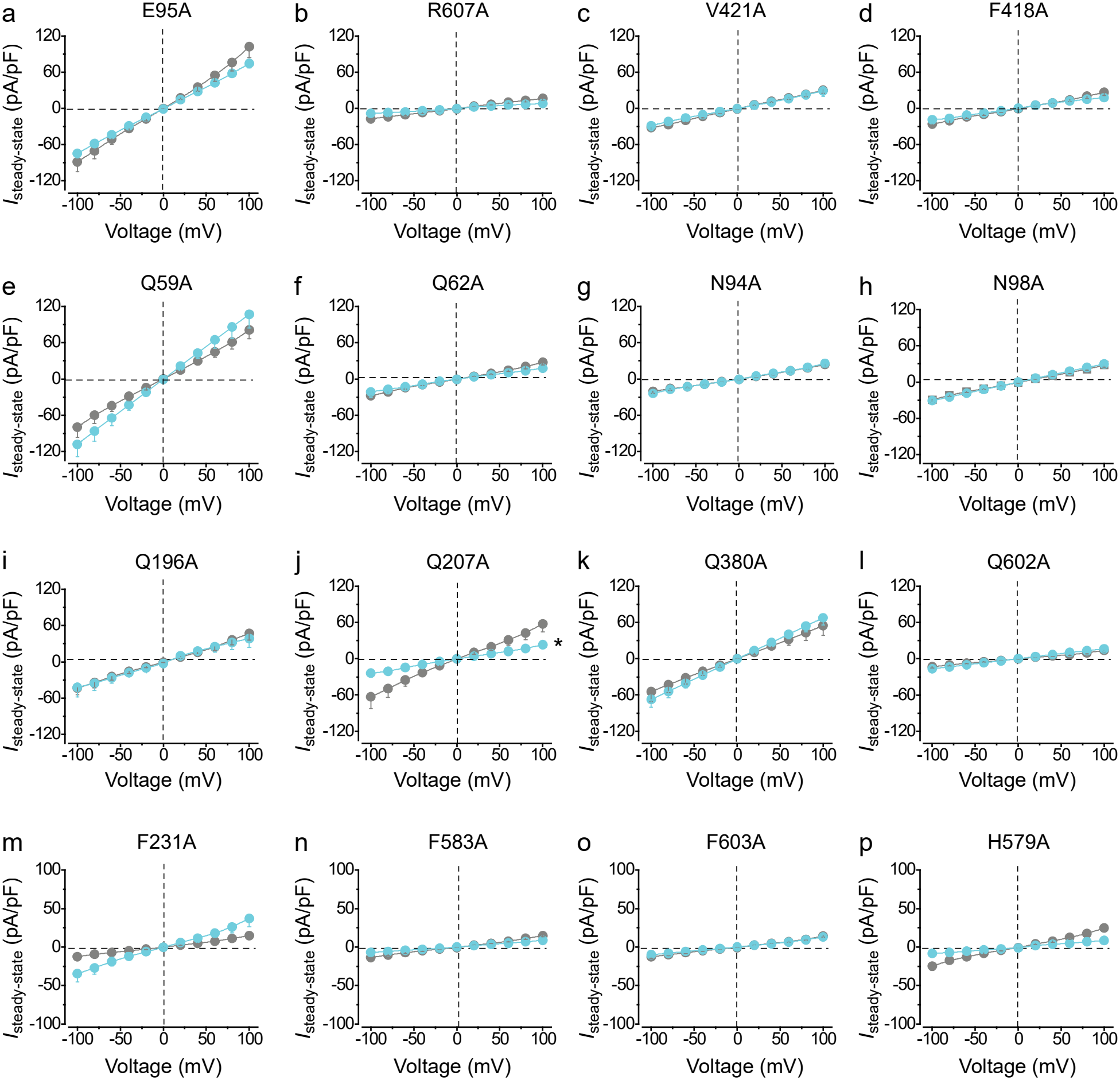
Functional analysis of critical residues involved in substrate binding. (**a-p**) I-V relationships from HEK293 cells expressing the indicated OATP2B1 mutant, namely E95A (**a**), R607A (**b**), V421A (**c**), F418A (**d**), Q59A (**e**), Q62A (**f**), N94A (**g**), N98A (**h**), Q196A (**i**), Q207A (**j**), Q380A (**k**), Q602A (**l**), F231A (**m**), F583A (**n**), F603A (**o**) or H579A (**p**) in the absence (gray) or presence of quercetin (blue); *n* = 5-6 for each point. \**p* < 0.05 compared to no quercetin treatment, by two-tailed unpaired Student’s *t* test. All error bars are presented as mean values ± SEM.

**Supplementary Table 1.** Cryo-EM data collection and refinement statistics for OATP2B1.

| State | OATP2B1 apo inward open |
|---|---|
| Data collection and processing |  |
| Microscope | CUMC Krios1 |
| Detector | K3 |
| Magnification | 105,000 |
| Voltage (kV) | 300 |
| Electron Exposure (e<sup>-</sup>/Å<sup>2</sup>) | 58 |
| Defocus Range (µm) | -0.6 – -2.0 micron |
| Pixel Size | 0.83 |
| Final symmetry imposed | C1 |
| Micrographs (#) | 6,185 |
| Initial particle images (#) | 5,143,897 |
| Final particle images (#) | 64,224 |
| Map resolution (Å) | 3.41 |
| FSC threshold | 0.143 |
| Refinement |  |
| Initial models used | AF-O94956-F1-model_v4 |
| Model composition |  |
| Non-hydrogen atoms | 4,350 |
| Protein residues | 569 |
| Ligand | 0 |
| B factor (mean, Å2) |  |
| Protein | 72.96 |
| Ligand | NA |
| R.m.s. deviations |  |
| Bond lengths (Å) (# > 4 sigma) | 0.005 (5) |
| Bond angles (deg.) (# > 4 sigma) | 0.845 (9) |
| Validation |  |
| MolProbity score | 2.32 |
| Clashscore | 15.61 |
| Poor rotamers (%) | 2.68 |
| Ramachandran Plot |  |
| Favored (%) | 95.71 |
| Allowed (%) | 4.29 |
| Disallowed (%) | 0 |
| CC_ligand | NA |

